# GPSW: a toolkit for Global Protein Stability profiling data analysis

**DOI:** 10.64898/2026.12.01.770503

**Authors:** Niek Wit, Hudson W. Coates, Richard T. Timms, James A. Nathan

## Abstract

**Motivation:** Dynamic regulation of the proteome is essential for cellular homeostasis, and its dysregulation underlies diverse human diseases. Global Protein Stability (GPS) profiling enables multiplexed, systems-level quantification of proteome turnover using fluorescent reporter libraries. However, no bioinformatic software exists for the analysis of this type of data.

**Results:** Here we describe GPSW, a dedicated Python package that implements the Snakemake workflow management system to deliver reproducible and scalable analysis of GPS profiling data. GPSW automatically generates extensive quality control metrics and essential summary statistics. In GPS libraries, each open reading frame (ORF) is represented by multiple reporter constructs carrying unique DNA barcodes, which act as independent measurements of the same protein. To minimise misclassification of differentially stable ORFs, GPSW optionally excludes barcodes whose reads are split between two separate sorting bins ("twin peaks"), which are unlikely to reflect a genuine biological effect. In a re-analysis of a published GPS profiling screen using the pan-Cullin-RING E3 ubiquitin ligase (CRL) inhibitor MLN4924, this filtering improved the concordance between barcodes associated with the same ORF.

**Availability and implementation:** GPSW is freely available for use via GitHub (https://github.com/niekwit/gps-orfeome) and Bioconda. Comprehensive documentation is found at https://gps-orfeome.readthedocs.io/. A permanent record of the code base is deposited at Zenodo (https://doi.org/10.5281/zenodo.15473715).

## 1 Introduction

Cellular homeostasis depends on the precise regulation of protein stability to balance protein synthesis and clearance across the proteome. Consequently, the half-life of proteins is tightly regulated. Dysregulated control of protein stability is implicated in various diseases, such as cancer and neurodegeneration (Popovic, et al., 2014; Zhang, et al., 2025). Techniques for high-throughput assessment of protein stability, such as Global Protein Stability (GPS) profiling, enable simultaneous stability monitoring of thousands of human protein-coding sequences (Bekturova, et al., 2025; Grant, et al., 2026; Koren, et al., 2018; Makaros, et al., 2023; Ramage, et al., 2026; Shimshon, et al., 2024; Timms, et al., 2023; Timms, et al., 2019; Yen and Elledge, 2008; Yen, et al., 2008; Zhang, et al., 2023).

First described in 2008 by the Elledge laboratory, GPS profiling is an expression screening approach which employs fluorescent reporters to track protein stability at the single-cell level (Yen and Elledge, 2008). The expression construct comprises a bicistronic transcript driven by a single constitutive promoter. This transcript contains *Discosoma* sp. red fluorescent protein (DsRed) separated by an internal ribosomal entry site (IRES) from enhanced green fluorescent protein (EGFP) fused to one of the open reading frames (ORF) in the library (**Fig. 1A**). While DsRed fluorescence levels remain constant and serve as an internal control, the EGFP signal depends on the stability (half-life) of its ORF fusion.

**Figure 1:**
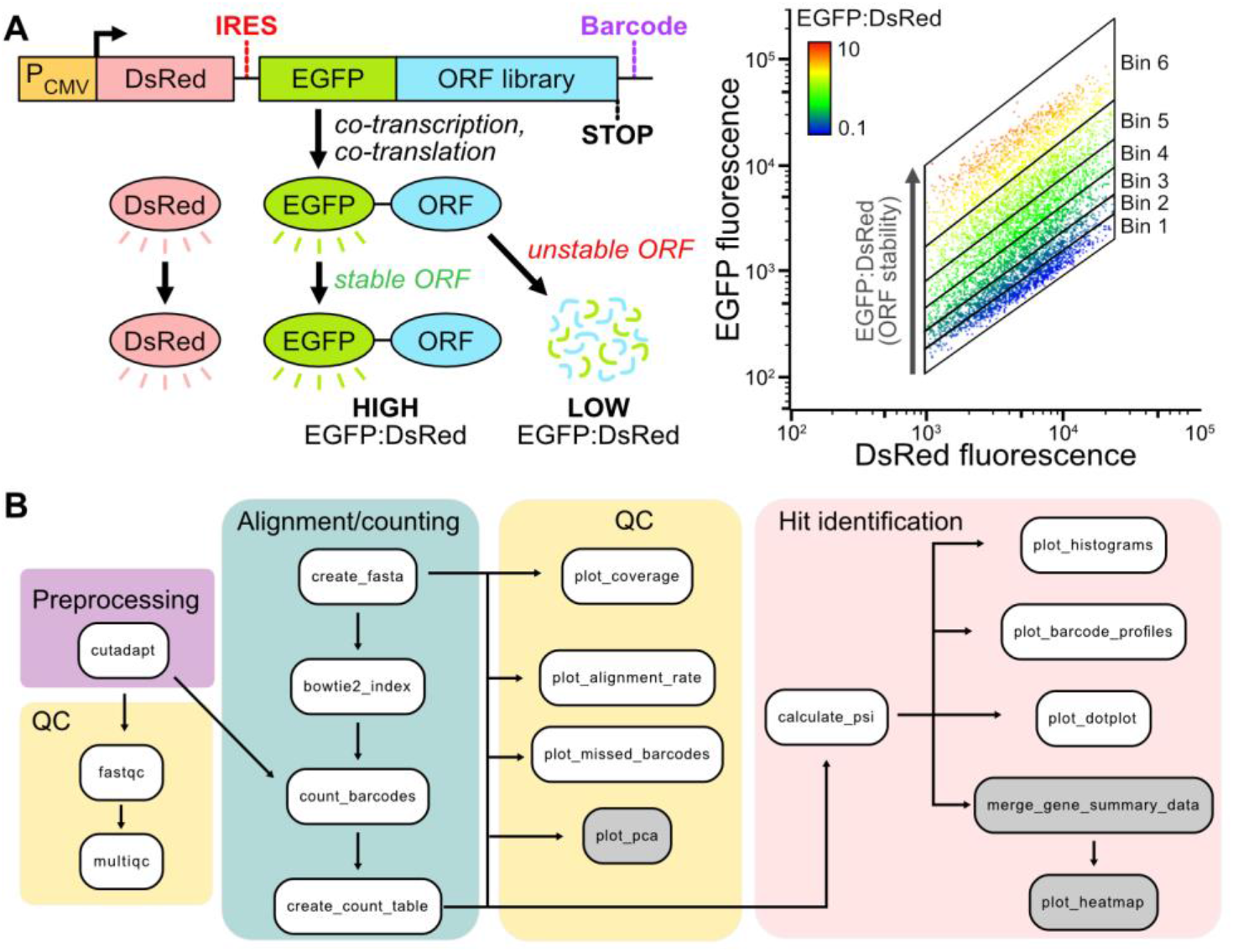
GPS profiling overview and GPSW design. A: Plasmid architecture of GPS profiling experiment. Each open reading frame (ORF) has a unique barcode sequence downstream of the stop codon. A GPS profiling library typically contains multiple barcode variants per ORF that serve as internal replicates. B: GPS profiling cell sorting strategy using six stability bins. In this example, cells sorted into bin 6 have a higher EGFP:DsRed ratio, and therefore a higher stability of their encoded ORF, than cells in bins 1–5. C: GPSW Snakemake workflow rules. Grey boxes indicate rules that are only executed when there are two or more test conditions.

**Figure 2:**
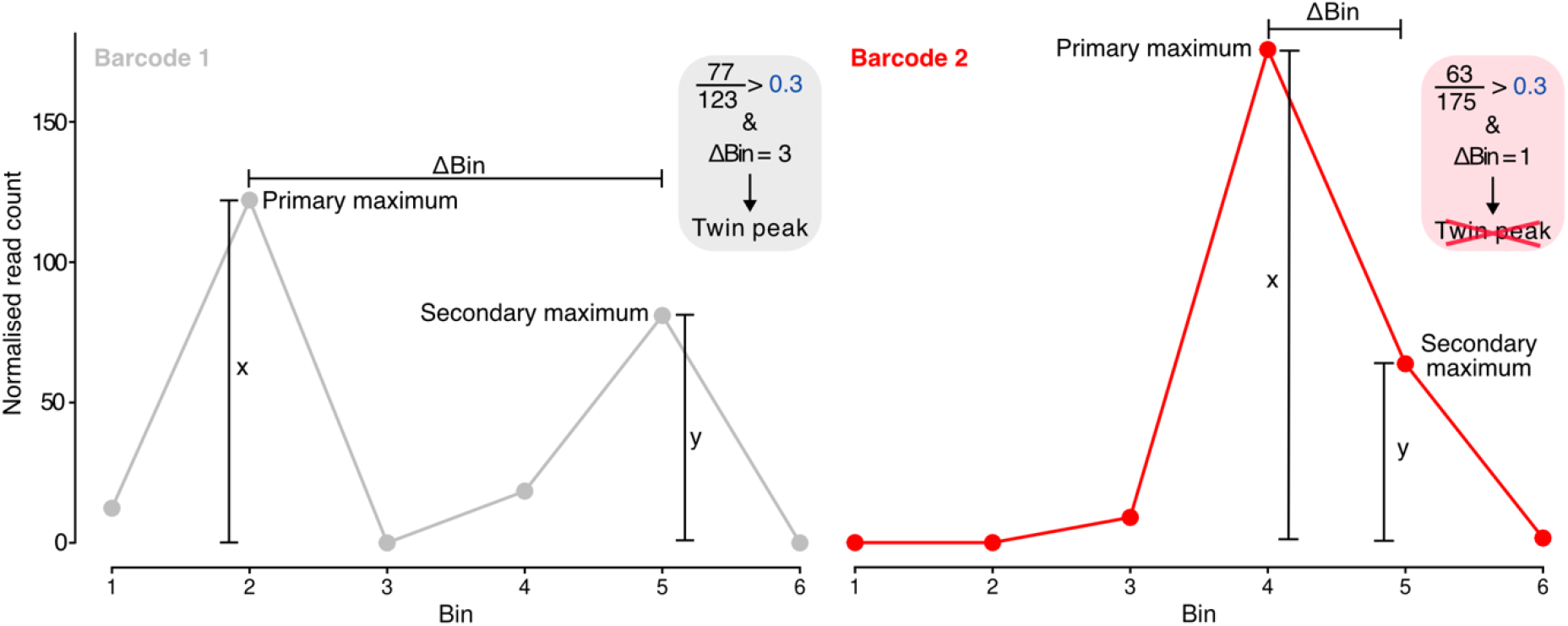
‘Twin peak’ identification algorithm. A barcode distribution is marked as a ‘twin peak’ if: (1) the ratio of the secondary maximum (y) and primary maximum (x) exceeds a user-defined threshold (default: 0.3, see **Suppl. Fig. S1**), and (2) the secondary maximum is two or more bins (ΔBin ≥2) from the primary maximum.

Therefore, the ratio between the EGFP and DsRed signals is proportional to the stability of a particular ORF fusion. GPS reporter constructs also contain a unique nucleotide ‘barcode’ downstream of the protein-coding components, allowing the stability of individual ORFs to be deconvoluted from complex pools using fluorescent-activated cell sorting (FACS) and next-generation sequencing (**Fig. 1B**). This strategy also provides internal replicates, as individual ORFs are typically represented by multiple unique barcodes.

By providing a systematic and quantitative approach for measuring post-translational regulation in living cells, GPS profiling has advanced our understanding of eukaryotic proteostasis. It has, for instance, enabled the discovery of the C-degron pathways through which degron motifs located at extreme C-termini of protein substrates dictate their protein stability (Koren, et al., 2018), and identified LRRC58 as a key regulator of cysteine homeostasis (Ramage, et al., 2026). Translating these complex high-throughput screens into robust biological findings, however, would be greatly expedited by tailored computational tools, a need that remains largely unmet. To resolve this, we present GPSW, a Python package that provides an end-to-end workflow for the quantitative analysis and interpretation of GPS profiling experiments, ensuring high reproducibility and standardized quality control.

## 2 Methods

General steps of the GPSW workflow are described in the Results section. Evaluation of twin peaks filtering in a published GPS dataset is described below.

### 2.1 Re-analysis of MLN4624 GPS profiling data

The published MLN4924 data set (Timms, et al., 2023) was analysed with cutadapt (Martin, 2011) with the settings “-g CCAGTAGGTCCACTATGAGT…AGCTGTGTAAGCGGAACTAG -m 24 -M 24 --discard-untrimmed". No mismatches were allowed during alignment with Bowtie2 (Langmead and Salzberg, 2012). The sum of all barcodes (SOB) threshold was set to 100, the proportion threshold for twin peak calling 0.3, and the minimum number of barcodes per ORF was set at 2.

### 2.2 Within-ORF barcode consistency

Different barcodes associated with same ORF are independent measurements of the same stability of the same protein, so their concordance was used as a measure of precision. For ORFs in the dataset with at least one twin peak barcode (explained in section 3.4) and at least three non-twin peak barcodes (n = 2,387), the deviation of each barcode was calculated as the absolute difference between its ΔPSI (PSI_test_ -PSI_control_) and the median ΔPSI of the other non-twin peak barcodes of the same ORF (leave-one-out principle). For each ORF, mean deviations of twin peak and non-twin peak barcodes were compared using a paired two-sided Wilcoxon signed-rank test.

To test whether removing twin peak barcodes reduced within-ORF variability more successfully than removing an equal number of random barcodes, we used a permutation test for ORFs with at least one twin peak barcode and at least two non-twin peak barcodes (n = 2,910). After removing twin-peak barcodes, we calculated the standard deviation (SD) of ΔPSI for each ORF and used the median across all ORFs as our observed statistic. A null distribution was generated by removing, for each ORF, the same number of randomly selected barcodes, repeated 1,000 times. The empirical p-value was calculated as:

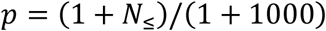

where *N*_≤_ is the number of the 1,000 permutations with a statistic less than or equal to the observed statistic (Phipson and Smyth, 2010).

For each ORF, we also calculated the fraction of random barcode removals producing a lower SD than twin peak removal, counting ties as one-half (Lancaster, 1961). If twin peak status is uninformative, this fraction is expected to be uniformly distributed. The distribution was compared with 0.5 using a one-sample two-sided Wilcoxon signed-rank test.

### 2.3 Recovery of known CRL substrates

MLN4924 treatment inhibits protein neddylation and therefore blocks the activity of Cullin-RING E3 ubiquitin ligases (CRLs); as a result, known CRL substrates are expected to be stabilised. To test if twin peak removal affected the recovery of these substrates in published MLN4924 GPS profiling data, literature-curated, human E3 ubiquitin ligase-substrate interactions were obtained from UbiBrowser 2.0 (Wang, et al., 2022). Substrates of E3 ubiquitin ligases classified as CRL substrate receptors (F-box, BTB, DWD/DCAF and SOCS/VHL BC-box), Cullins or RBX1/2, were considered known CRL substrates (163 ORFs in the dataset). Substrates of HECT E3 ligases and APC/C, which do not depend on neddylation, were used as a control set (164 ORFs, not overlapping with the CRL set). ORFs were ranked by ΔPSI with and without twin peak filtering, and the separation of known CRL substrates from all other ORFs was quantified as the area under the receiver operating characteristic curve (AUC). AUCs of the two analyses were compared using a paired two-sided DeLong test. To exclude that differences arose solely because filtering increases ΔPSI of ORFs with twin peaks in general, the comparison was repeated (i) within ORFs with twin peaks only and (ii) against a ranking in which the ΔPSI of every ORF with twin peaks was increased by the median filtering-induced shift.

Because ORFs without twin peaks are unaffected by filtering, their AUC represents the recovery achievable with this assay and reference set. AUCs with 95% confidence intervals (DeLong variance) were calculated for known CRL substrates without twin peaks (n = 100) and with twin peaks (n = 63), the latter with and without filtering. AUCs of ORFs with and without twin peaks were compared using an unpaired DeLong test, and AUCs with and without filtering using a paired DeLong test (DeLong, et al., 1988).

Finally, for ORFs with twin peaks, the change in ΔPSI caused by filtering (ΔPSI with twin peaks excluded minus ΔPSI with twin peaks included) was compared between known CRL substrates (n = 63) and other ORFs (n = 2,847) using a two-sided Wilcoxon rank-sum test.

### 2.4 Software

Analyses were performed in R 4.5.1 using the tidyverse (2.0.0; dplyr 1.2.1, ggplot2 4.0.3), cowplot (1.2.0) and patchwork (1.3.2) packages. AUCs, their 95% confidence intervals and DeLong tests were computed with pROC (1.19.0.1) (Robin, et al., 2011). Scripts to generate **Fig. 3-5** and **Supplementary Fig. 1** are available at https://github.com/niekwit/gpsw_2026. The workflow code is available at https://github.com/niekwit/gps-orfeome.

**Figure 3.**
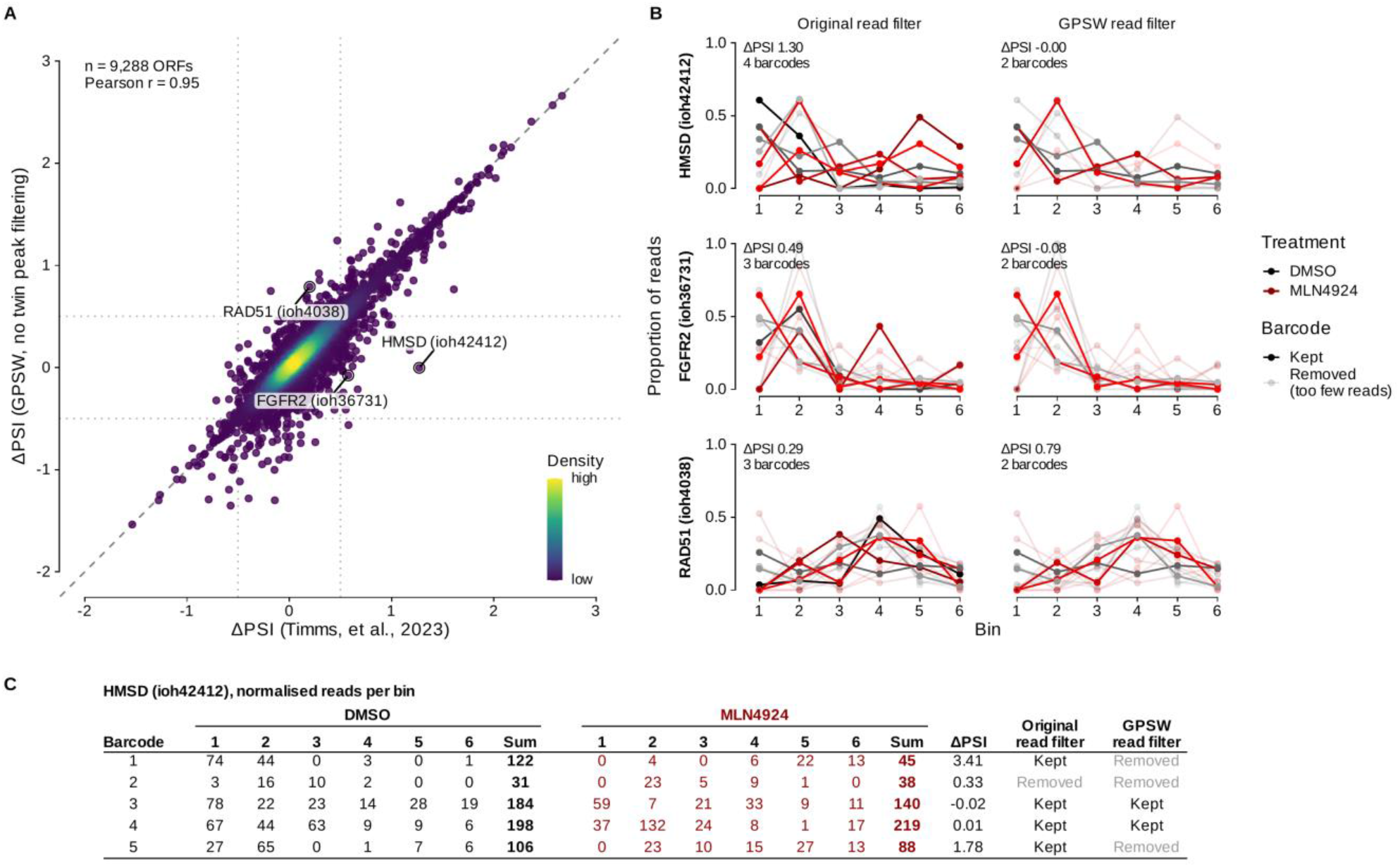
GPSW reproduces published MLN4924 GPS profiling results. A: ORF-level ΔPSI output (MLN4924 vs DMSO) from a published analysis (Timms, et al., 2023) versus GPSW re-analysis for ORFs (n = 9,288). Twin peak filtering was not performed. Points are coloured by local point density. Dashed line: perfect agreement of ΔPSI values; dotted lines: hit thresholds for the screen (|ΔPSI| = 0.5). The labelled ORFs have the largest ΔPSI difference amongst those where ΔPSI was close to zero (|ΔPSI| < 0.2) in one analysis and exceeding the hit threshold in another. B: Barcode read distributions for the ORFs labelled in (A) (DMSO: black to grey; MLN4924: dark red to red). Raw data was re-analysed with two different read filters. Left: barcodes included in ΔPSI calculations using the minimum read count filter of the published analysis (DMSO: >100 reads; MLN4924: >1 read). This correlated highly with the ΔPSI output of the published analysis (Pearson’s r=0.97). Right: barcodes included in ΔPSI calculations using GPSW (>100 reads in each condition). Barcodes removed by the respective read count filters are translucent. The number of retained barcodes and resulting ORF ΔPSI values are indicated in each panel. C: Normalised barcode read counts for HMSD (ORF ID: ioh42412) as depicted in (B). The sum of barcode reads per condition, barcode ΔPSI value, and exclusion by read count filters in the original analysis or GPSW analysis are indicated. For example, barcodes 1 and 5 have low sequencing depth in the MLN4924 condition. They are retained by the original read count filter but not the GPSW filter, changing the ORF ΔPSI value.

**Figure 4.**
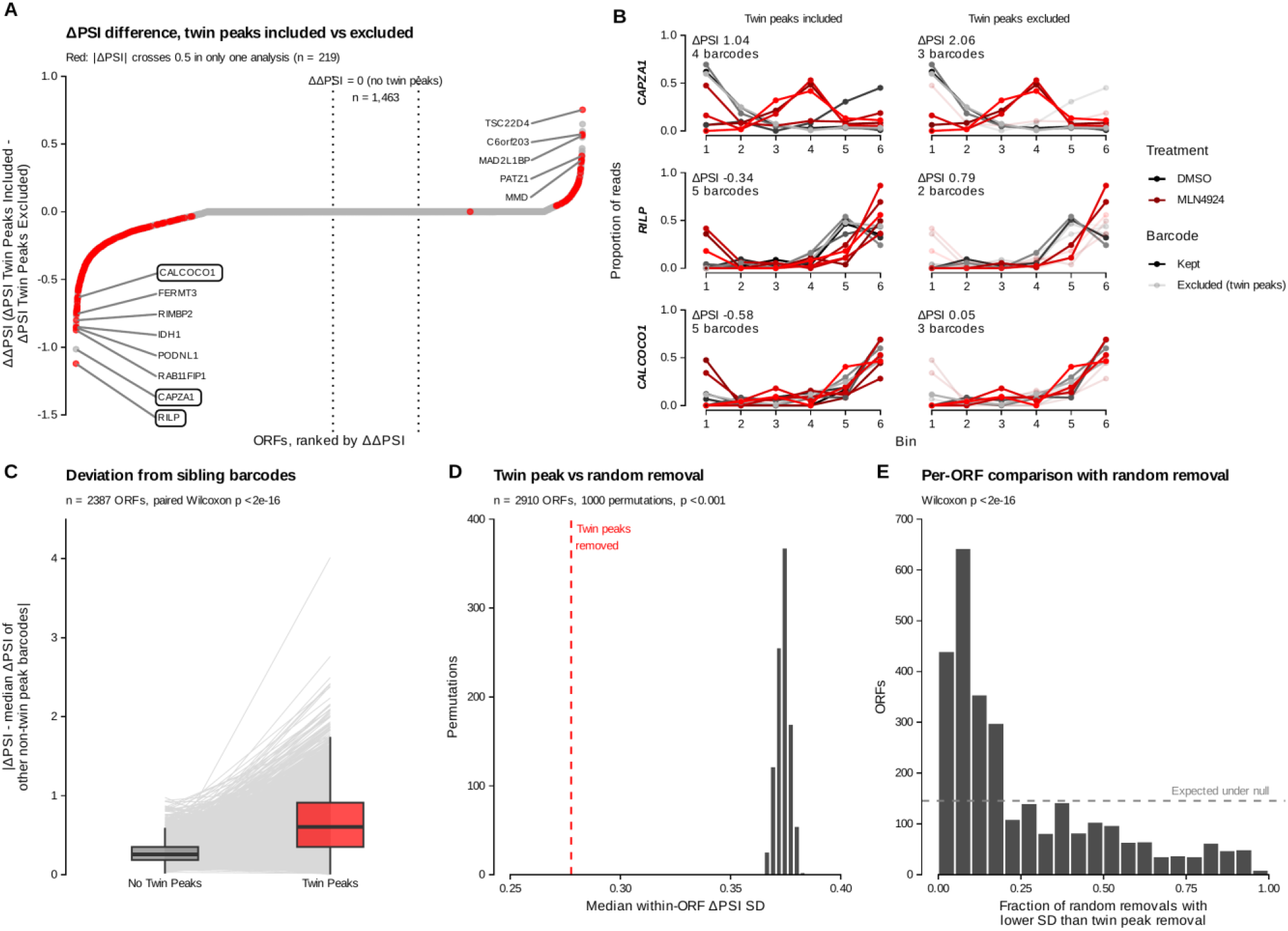
Twin peak filtering improves the consistency of ORF stability estimates. Barcodes associated with the same ORF are independent measurements of the same protein and should therefore report similar changes in stability (ΔPSI, MLN4924 vs DMSO). (A,B) illustrate the effect of twin peak filtering, and (C-E) test whether twin peak barcodes reduce this agreement. A: Changes in ORF ΔPSI values when twin peak barcodes are included versus excluded (ΔΔPSI), with ORFs ranked by ΔΔPSI. ORFs without twin peak barcodes are unaffected by filtering (ΔΔPSI = 0; between dotted lines). ORFs where including or excluding twin peak barcodes affects its classification as a hit (|ΔPSI|> 0.5) are indicated in red. B: Barcode read distributions for the ORFs circled in (A) (DMSO: black to grey; MLN4924: dark red to red). Left: barcodes with twin peaks included. Right: barcodes with twin peaks excluded (translucent). The resulting ORF ΔPSI values are indicated in each panel. C: Effect of twin peak removal on ΔPSI variance. Within each ORF, the mean deviation of individual barcode ΔPSI values from the median ΔPSI of ‘sibling’, non-twin peak barcodes was compared for barcodes containing twin peaks (red) or without twin peaks (grey). Data for each ORF are connected by grey lines (n = 2387; paired Wilcoxon signed-rank test). D: Comparison of twin peak removal with random barcode removal. Removing any barcodes changes the within-ORF ΔPSI spread. As a control, the same number of barcodes as twin peak filtering removes from each ORF were removed at random instead. This was repeated 1,000 times. Each time, the SD of ΔPSI was calculated for each ORF and the median taken across all ORFs (n = 2,910). Histogram: medians of the 1,000 random removals. Red dashed line: median SD after twin peak removal. One-sided empirical permutation p-value. E: Data from (D) for individual ORFs, indicating the fraction of random barcode removals that produced a lower SD than twin peak removal (ties counted as one-half). If twin peak status were uninformative, fractions would be evenly distributed (dashed line). Values near 0 indicate twin peak removal outperforms random removal. One-sample Wilcoxon signed-rank test against 0.5.

**Figure 5.**
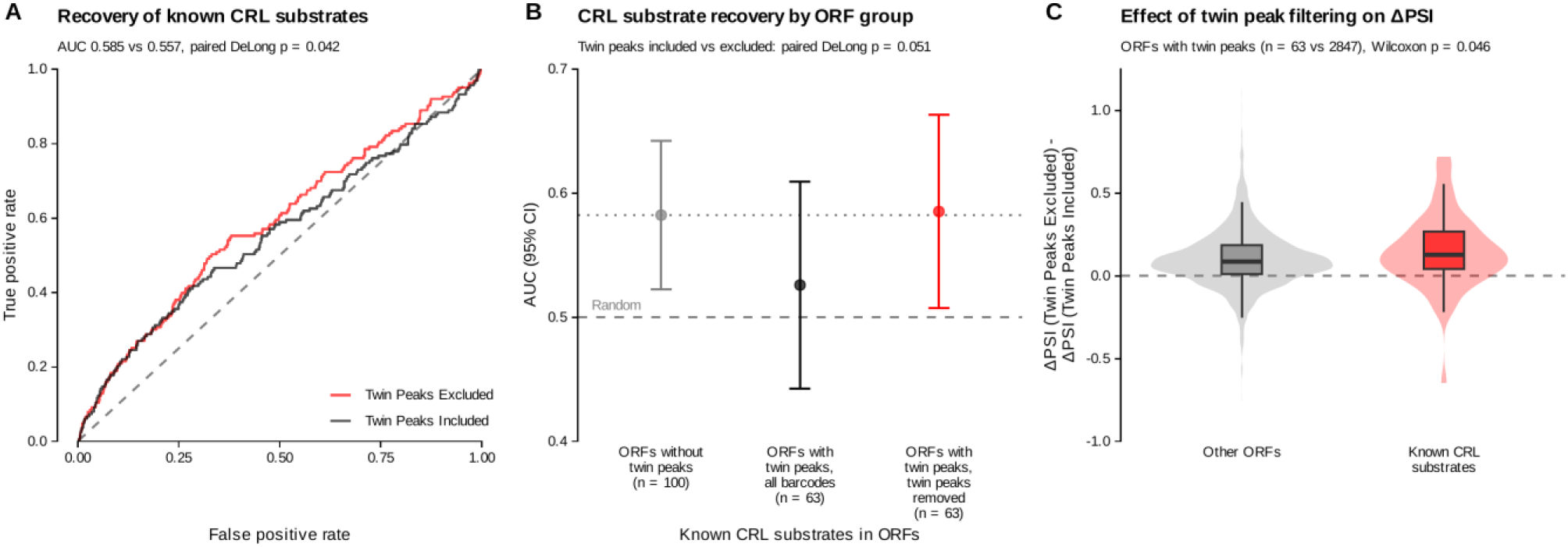
Effect of twin peak filtering on the recovery of known CRL substrates. A: Receiver operating characteristic (ROC) curves for separating known CRL substrate ORFs (literature-curated, UbiBrowser 2.0 (Wang, et al., 2022); n = 163) from all other ORFs (n = 8,523) in MLN4924 screening data. ORFs are ranked by ΔPSI with twin peaks excluded (red) or included (black). The diagonal indicates random ranking. Paired DeLong test. B: Recovery of known CRL substrates, analysed separately for ORFs without twin peak barcodes (100 substrates vs 5,676 other ORFs) and ORFs with twin peak barcodes (63 substrates vs 2,847 other ORFs). ORFs without twin peaks (grey) are unaffected by filtering, so their AUC (dotted line) indicates the recovery of CRL substrates achievable with this assay and reference set. For ORFs with twin peaks, AUCs are shown when twin peaks are included (black) or excluded (red). Dashed line: random (AUC 0.5). Error bars: 95% confidence intervals (DeLong). Paired DeLong test for twin peaks included vs excluded. C: Change in ΔPSI when twin peak barcodes are removed, for known CRL substrates (n = 63) and other ORFs with twin peak barcodes (n = 2,847). Positive values mean the ORF appears more stable after filtering. This tests if filtering specifically increases the ΔPSI of ORFs expected to be stabilised by MLN4924, rather than all ORFs with twin peaks. Wilcoxon rank-sum test. Boxplots show the median and interquartile range; whiskers extend to 1.5x the interquartile range. Violins show the distribution of all values.

## 3 Implementation

### 3.1 GPSW subcommands

GPSW is a Python package that consists of two subcommands: "fetch” and “run”. The “fetch” subcommand retrieves a versioned (default: latest) Snakemake workflow (Köster and Rahmann, 2012) from the GPSW GitHub repository. Users can decide to include test data, allowing them to test the software on their computer system before running it with their own data.

To execute the workflow, the “run” subcommand is used, which 1) executes a dry run of the analysis, 2) creates the rule graph in PDF format, 3) executes the actual workflow, (**Fig. 1C**) and, upon successful completion of the workflow, 4) creates a report that includes metadata of the workflow run and output files. The path to a Snakemake profile YAML file can be provided on the first execution of “run”, such that the Snakemake command line arguments can be configured automatically. GPSW stores the path of this file so that with subsequent executions of “run” this file is found automatically.

For data analysis, a Snakemake workflow is executed to provide scalable and reproducible data analysis. The GPSW Snakemake workflow supports both Conda software environments (Grüning, et al., 2018) and containerisation using Apptainer (formerly Singularity (Sochat, et al., 2017)). When Apptainer is applied, a pre-built Docker image containing all required Conda environments is downloaded from https://hub.docker.com/u/niekwit, which is converted by Snakemake to an Apptainer image. Moreover, Snakemake allows for excellent scalability as it can be run on both local machines and High-Performance Computing clusters/cloud platforms without the need to modify the codebase.

### 3.2 Configuration of the workflow

A YAML file (config.yaml) is used to provide experiment information and analysis parameters. The following experiment information needs to be provided by the user: 1) names of test and control conditions that will be compared in a pair-wise manner, 2) bin number in the flow cytometry sorting step, 3) adapter trimming parameters to process the raw sequencing reads, and 4) ORF library information stored in a CSV file (unique barcode ID, ORF ID, gene ID and barcode sequence).

If cells are sorted into a single population (bin_number: 1), GPSW skips the PSI calculation and instead compares barcode counts between test and control samples using MAGeCK (Li, et al., 2014) and/or DrugZ (Colic, et al., 2019), with barcodes and ORFs taking the place of guide RNAs and genes, respectively. MAGeCK and DrugZ settings, including additional arguments and the set of control barcodes used for normalisation (default: all barcodes), are specified in config.yaml.

### 3.3 Reads pre-processing and barcode counting

GPSW accepts compressed (either gzip or bzip2) raw sequencing data (FASTQ format) of each sample of sorted cells from each bin. Adapter trimming of this raw data is performed by cutadapt (Martin, 2011), and the config.yaml allows for highly flexible use of cutadapt to accommodate many sequencing library types.

Following adapter trimming, the resulting barcode-only reads are mapped to a barcode library using Bowtie2 (Langmead and Salzberg, 2012). The reference index for this alignment is derived from a FASTA file containing unique barcode IDs and sequences, which is automatically constructed from the user-supplied ORF library CSV file. The Bowtie2 alignment output is processed by a Shell command that extracts the barcode names and counts unique barcode instances. All count summaries of each sample are then aggregated into a single file that will be used to calculate the Protein Stability Index (PSI).

### 3.4 Filtering and normalising barcode count data

Prior to read count normalisation, barcodes with zero counts across all samples are removed. The remaining barcode counts are then normalised to the sample with the highest total read count. Subsequently, the sum of barcode reads across all bins for each experimental condition is calculated and must exceed a user-defined threshold specified in config.yaml (default: 100). Next, only ORFs with a user-defined minimum number of barcodes are retained (default: 1). An optional filtering step is applied to remove barcodes with a stability distribution that is unlikely to be biologically plausible, which we term ‘twin peak’ barcodes (see **Fig. 2**). A barcode is flagged as a twin peak if its distribution has a secondary maximum that: (1) exceeds a user-defined threshold relative to the primary maximum, and (2) is at least two bins from the primary maximum. If desired, twin peak barcodes are then omitted from all conditions across the entire analysis. Finally, for each barcode, normalized read counts in each sort bin are converted to proportions by dividing by the barcode’s total read count across all bins within that condition, yielding the fraction of reads in each bin independently for the test and reference conditions.

### 3.5 Protein Stability Index calculation

The standard quantitative metric for GPS profiling experiments is the Protein Stability Index (PSI) (Yen, et al., 2008), which is defined as:

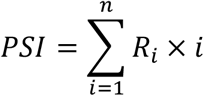

where *R_i_* is the proportion of the Illumina reads for an ORF in a bin *i*, *n* is the number of bins,and *i* is the bin number. PSI is calculated for pairwise experimental conditions and subtracted to obtain ΔPSI (PSI_test_ -PSI_control_) for each ORF barcode. Negative ΔPSI values indicate a barcoded ORF is less stable in the test condition than the control condition, while positive values indicate it is more stable. The mean and standard deviation (SD) are then calculated for each ORF from its individual barcode ΔPSI values. As many ORFs in the library are represented by only a few barcodes, large mean ΔPSI values can be driven by one outlying barcode. Therefore, we also report the number of concordant barcodes for each ORF, defined as the number of non-twin peak barcodes whose ΔPSI has the same sign as the mean ORF ΔPSI. If twin peak exclusion is enabled, barcodes with twin peaks are not counted.

### 3.6 Quality control

GPSW generates an extensive array of quality control figures/analyses. FastQC (https://github.com/s-andrews/FastQC) and MultiQC (Ewels, et al., 2016) summarise the adapter trimming efficiency, as well as other QC metrics for raw FASTQ files. Custom R scripts plot the following:

- Alignment rates of quality trimmed FASTQ to the barcode library.
- Sequence coverage of each sample (number of aligned reads / barcode library size).
- Missing barcodes in each sample.
- Histograms of:

◦ Sum of barcode reads (SOB) per ORF and per condition.
◦ PSI values per condition.
◦ ΔPSI values.
◦ SD of all ΔPSI values.

- Principal component analysis of all conditions (only with >1 test condition).
- Precision analysis of ratio sweeps for twin peak thresholds (see Supplementary Figure S1)

### 3.7 Hit identification

The ‘calculate_psi’ rule (**Fig. 1C**) also classifies ORFs as hits based on ΔPSI thresholds: values exceeding a user-defined positive cutoff define stabilised ORFs (default: 0.5), and those below a corresponding negative cutoff define destabilised ORFs. Rankings are not weighted by within-ORF barcode variance, as these estimates are too unstable when an ORF is represented by a small number of barcodes. Graphical outputs include barcode profiles for each hit ORF (displaying the ΔPSI mean and SD, and number of concordant barcodes) and a dot plot summarizing the entire ORF library. Additionally, GPSW outputs two text files: one for barcode-level results and another for ORF-level results and rankings.

## 4 Results

### 4.1 Workflow performance

We benchmarked GPSW on a published GPS profiling data set (Timms, et al., 2023) using a ΔPSI cutoff of 0.5. In this study, CRL substrates were identified by comparing ORF stability in the presence or absence of MLN4924 (Soucy, et al., 2009). For this dataset, the implementation of Snakemake for GPSW workflow management allowed very efficient resource use: when executed using a Dell Precision 7820 system with a dual CPU (2x Intel Xeon Silver 4214, 12 cores/24 threads in parallel per CPU, at 3.2 GHz) with 128 GiB of RAM, running Ubuntu GNU/Linux (20.04.6 LTS x86_64), with 32 threads allocated to the analysis, the workflow completed in approximately 5 minutes. On an Apple MacBook Pro M1 system with 8 cores/16 GiB of RAM (MacOS 15.6.1), the workflow completed in just over 13 minutes when 8 cores were allocated to the analysis.

To verify that GPSW reproduced published results, we reanalysed the raw sequencing data of the MLN4924 screen. Twin peak filtering was disabled, as it was not used in the original analysis. The ORF ΔPSI values produced by GPSW correlated closely with published values (Pearson’s r = 0.95, n = 9,288 ORFs; **Fig. 3A**). The larger differences are likely due to the stricter barcode filtering of GPSW, where a minimum number of reads (default: 100) is required in each condition, rather than solely the control condition, as was used in the published analysis (**Fig. 3B,C**). This stricter filtering ensures that only barcodes with high sequencing depth across the entire experiment are considered for ΔPSI calculations.

### 4.2 Twin peak filtering improves the consistency of ΔPSI values

GPSW has an optional filtering step to exclude biologically implausible twin peak barcodes. To test if their removal affects ORF assignment as hits, we re-analysed the MLN4924 GPS profiling dataset with and without twin peak filtering. We assessed both the consistency between barcodes of the same ORF, and the ability to recover known CRL substrates from a curated repository (**Fig. 4 and 5**). The ΔPSI values with and without twin peak filtering were highly correlated (Pearson’s r = 0.93, p-value < 2.2e-16), indicating most ORFs were not significantly affected by their removal. However, in some cases, excluding twin peak barcodes had a major effect on ΔPSI (**Fig. 4A,B**). For example, CALCOCO1 was classified as a destabilised hit when twin peaks were included (ΔPSI =−0.58) but failed to reach the hit threshold (|ΔPSI| > 0.5) upon their removal (ΔPSI =0.05), suggesting a false positive. Conversely, RILP was not a hit when twin peaks were included (ΔPSI =−0.34), but became one after filtering (ΔPSI =0.79). In some cases, effect sizes had been underestimated: the ΔPSI value for the stabilised hit CAPZA1 increased from 1.04 to 2.06 after twin peak removal.

Although each ORF in the GPS library is represented by on average 5 distinct barcodes, the protein-coding components of these constructs are identical. Therefore, changes in stability should be consistent across barcodes. This allows us to more systematically evaluate twin peak filtering. We thus tested if its inclusion improved the concordance between barcodes of the same ORF. In the MLN4924 dataset, twin peak barcodes deviated from their ‘sibling’ ORF barcodes to a greater extent than non-twin peak barcodes (median deviation: 0.61 vs 0.26; p < 2.2 x 10^-16^; **Fig. 4C**). For most ORFs, excluding the twin peak barcodes was more effective at reducing the within-ORF ΔPSI variance (median SD: 0.28 vs 0.40) than excluding an equivalent number of random barcodes (0.37; p < 0.001) (**Fig. 4D,E**). Therefore, twin peak removal improves the consistency of reported stability changes for a given ORF.

We next tested if twin peak filtering improved the recovery of known CRL substrates (UbiBrowser 2.0), which are expected to be stabilised by MLN4924. Filtering slightly increased the ΔPSI of known substrates relative to other ORFs (AUC 0.59 vs 0.56, where 0.5 means no enrichment; paired DeLong test, p = 0.04; **Fig. 5A**). Most of this improvement was in CRL substrate ORFs with twin peak barcodes, where recovery rose from near random (AUC 0.53) to become similar to CRL substrate ORFs without twin peak barcodes (0.59 vs 0.58; **Fig. 5**B). Among ORFs with twin peak barcodes, filtering tended to increase ΔPSI more for known CRL substrates than for other ORFs, although the difference was small (median +0.13 vs +0.09; p = 0.046; **Fig. 5C**). However, enrichment of known CRL substrates was weak even for ORFs without twin peak barcodes (AUC ∼0.6), and as the effect of filtering could only be tested for 63 twin peak-containing substrates, the magnitude of the benefit is difficult to estimate. Overall, twin peak filtering improves the consistency of ORF stability estimates, with a smaller, less certain benefit in identifying known CRL substrates.

## 5 Discussion and conclusion

Quantifying protein stability using high-throughput methods is vital to elucidate mechanisms of cellular homeostasis which, when disrupted, lead to diseases such as cancer and neurodegeneration. Global Protein Stability (GPS) profiling enables scalable and unbiased analysis of protein stability. We have developed the Python package GPSW for the analysis of GPS profiling data, which to our knowledge has no complete bioinformatic solution. GPSW is a command line tool that implements a resource-efficient Snakemake workflow for the entire analysis pipeline, which completed in 5-13 minutes depending on the system used. Another advantage of Snakemake is its implementation of Conda software environments and/or containerisation to ensure computational robustness. The utility of bioinformatic tools is often limited by inadequate documentation; however, we have created extensive documentation for GPSW (available at: https://gps-orfeome.readthedocs.io/). In addition to its source code deposited in a publicly available GitHub repository, GPSW is distributed via Bioconda (Grüning, et al., 2018) and archived at Zenodo (European Organization for Nuclear and OpenAire, 2013). Bioconda integration simplifies installation of the software and ensures environmental reproducibility, thereby adhering to established bioinformatic software distribution standards.

The primary metric in GPS profiling is the differential Protein Stability Index (ΔPSI) between experimental conditions, which reflects changes in the stability of individually barcoded ORF sequences. Our investigations reveal this metric is susceptible to distortion by individual ORF barcodes with potentially non-biological ’twin peak’ distributions. Here, we developed an algorithm with user-specified thresholds to identify and exclude these potential artifacts, which we show improves the precision of the ΔPSI estimation. We therefore recommend twin peak filtering as a routine quality control step in GPS profiling analyses, particularly for ORFs represented by few barcodes where a single aberrant barcode can strongly affect the estimated ΔPSI. Due to the limited availability of public GPS profiling data, our approach was developed and evaluated on the available single dataset (MLN4924 treatment) with a curated group of expected proteins (i.e. CLR substrates) that enables testing recovery. This leaves broader cross-study validation to future benchmarking as more datasets emerge.

While GPSW provides a robust differential stability analysis, it is currently optimised for pairwise comparisons between two experimental conditions. While effective for basic drug-versus-vehicle or knockout-versus-wildtype screens, this may represent a limitation in more complex experimental designs. Future iterations of the software could, for example, expand its functionality to time-course analyses, which would allow temporal characterization of protein degradation kinetics.

To facilitate downstream analysis, we have also developed a suite of standalone scripts (https://github.com/niekwit/gps-orfeome-tools) that directly accept GPSW outputs. For example, a visualization script for generating publication-quality profile plots is included, as well as a utility to extract and convert ORF hits and a user-provided annotation file into a FASTA file. The latter enables seamless integration with external bioinformatics tools, such as those used for sequence motif discovery.

Finally, while multi-bin GPS profiling measures the full distribution of ORF stability, it requires sorting and sequencing multiple populations. GPSW also supports a simpler single-gate design (bin_number: 1) where barcode abundance is compared between a sorted gate and control population. Here, the data mirrors pooled CRISPR screens, allowing GPSW to run tools like MAGeCK or DrugZ to call ORF hits with formal error rates (FDRs). Moreover, this single-gate approach could also accommodate screening non-fluorescently tagged, barcoded ORF libraries for their effect on a downstream fluorescent reporter. However, single-gate experiments cannot distinguish the magnitude of ORF stability changes, which requires the higher resolution of multi-bin sorting. Consequently, single-bin screens are best suited to very large, multi-condition screens, or repeated screens to follow-up candidate ORFs. Multi-bin profiling remains the method of choice for quantifying proteome-wide stability changes, for which GPSW provides a complete workflow to facilitate new discoveries.

## Author contributions

Niek Wit (Conceptualisation, Methodology, Software, Writing-original draft, Supervision [equal]), Hudson Coates (Conceptualisation, Methodology, Writing-editing), Richard Timms (Funding acquisition, Methodology, Writing-editing), James Nathan (Conceptualisation, Methodology, Writing-editing, Funding acquisition, Supervision [equal]).

## Declaration of generative AI and AI-assisted technologies in the writing process

The authors used Claude Code (Anthropic) during the preparation of this manuscript and supplementary materials. In particular, the code to create figures 3, 4, 5 and Supplementary figure S1 were created with the help of Claude Code. It was also used to make sure the text describing figures 4, 5, and S1 was accurate. Finally, Claude Code assisted with creating consistent panels and scaling for the above-mentioned figures using the R package Patchwork. The authors reviewed, verified, and, where necessary, revised the Claude Code-assisted content, and take full responsibility for the data, analyses, scientific content, visual design of the figures, and final publication. The workflow code and documentation for GPSW was generated without the assistance of Claude Code.

## Data availability

Raw data is available upon request with the communicating authors.

## Acknowledgements

This work was supported by an MRC project grant (MR/X008118/1) to J.A. Nathan. Work in the Timms laboratory is supported by an ERC Starting Grant (ERC-2024-STG 101160971).

---

**Supplementary Figure S1.**
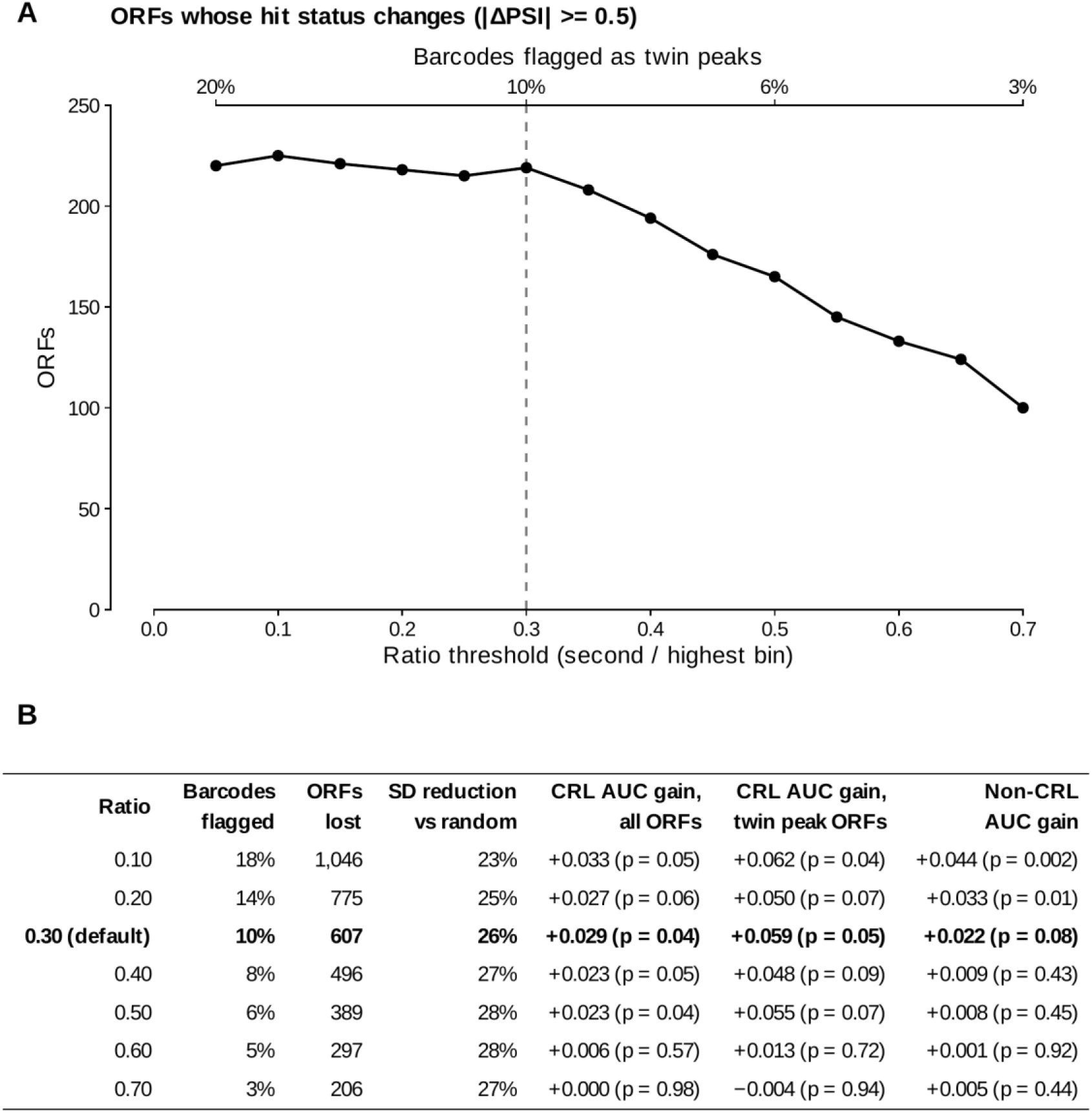
Sensitivity of twin peak filtering to ratio thresholds. Analysis of the MLN4924 dataset was repeated with twin peaks called at ratio thresholds (secondary maximum / primary maximum) between 0.05 and 0.7, with ΔBin = 2. A: Number of ORFs whose hit status (|ΔPSI| >= 0.5) differs when twin peak barcodes are included or excluded. Upper x-axis: fraction of barcodes flagged as twin peak. Dashed line: default threshold for GPSW (0.3). B: Effect of twin peak thresholds on: fraction of barcodes flagged; ORFs lost because fewer than two barcodes remained; reduction in median SD of ORF ΔPSI values versus random barcode removal (as in Fig. 4D); AUC gain for known CRL substrates among all ORFs (as in Fig. 5A), among ORFs with twin peak barcodes (as in Fig. 5B), or among substrates of neddylation-independent HECT E3 ligases and APC/C (non-CRL). p-values: paired DeLong test, not corrected for the number of thresholds tested. The default threshold is shown in bold.

